# Gut Microbiota Transmit Intestinal Immune-Related Transcriptional Signatures of Early-Life BDE-99 Exposure

**DOI:** 10.64898/2026.12.05.771644

**Authors:** Cayen Rong, Isabelle Ngo, Joe Lim, Julia Yue Cui

**Author notes:** Send correspondence to: Julia Yue Cui, PhD, ATS, DABT Professor and Department Head And, Joe Lim, MS, PhD Postdoctoral Fellow.

## Abstract

Although 2,2′,4,4′,5-pentabromodiphenyl ether (BDE-99) is a legacy brominated flame retardant, its environmental persistence, bioaccumulation, and continued presence in diet and breast milk raise concerns about the long-term consequences of early-life exposure. We hypothesized that developmental BDE-99 exposure induces persistent intestinal transcriptional alterations partially mediated by the gut microbiota and transferable to unexposed hosts through fecal microbiota transplantation (FMT). Mice were exposed to BDE-99 or vehicle on postnatal days 2-4 and examined at 15 months of age. Large-intestinal microbiota were characterized using shotgun metagenomic sequencing and transplanted into germ-free recipients. Following 30 days of colonization, intestinal transcriptomic profiles of FMT recipients were compared with those of donors. Direct BDE-99 exposure resulted in 557 differentially expressed genes (DEGs; 356 upregulated and 201 downregulated), whereas BDE-99-associated FMT resulted in 142 DEGs (48 upregulated and 94 downregulated). Among 43 shared DEGs, 37 were concordantly regulated, including five upregulated immunoglobulin variable-region genes and 32 downregulated genes enriched in type I interferon signaling and antiviral responses. Direct exposure predominantly increased expression of genes involved in lipid metabolism, biological oxidation, and xenobiotic biotransformation, including phase II conjugation, whereas BDE-99-associated FMT predominantly suppressed genes associated with antimicrobial peptides, mucosal defense, and nutrient-related processes. Microbiome-transcriptome correlation analyses identified bacterial species associated with opposing immunoglobulin- and interferon-related transcriptional signatures. Collectively, these findings demonstrated that early-life BDE-99 exposure induces persistent intestinal metabolic and immune-related transcriptional alterations, a subset of which is reproduced through FMT, supporting a potential microbiota-mediated contribution to long-term intestinal dysregulation following developmental chemical exposure.

## INTRODUCTION

Polybrominated diphenyl ethers (PBDEs) are a class of legacy brominated flame retardants historically incorporated into consumer products, including furniture, textiles, electronics, and building materials, to reduce flammability (Jinhui et al. 2017; Johnson-Restrepo and Kannan 2009). Due to their environmental persistence, bioaccumulation, and toxicological concerns, commercial pentaBDE and octaBDE formulations were phased out in the United States in 2004 and subsequently subjected to international restrictions. Nevertheless, PBDEs remain widespread environmental contaminants, with continued human exposure occurring through diet, household dust, and other environmental sources (Abballe et al. 2026; Frederiksen et al. 2009). Among these compounds, 2,2′,4,4′,5-pentabromodiphenyl ether (BDE-99) is a major congener of commercial pentaBDE mixtures and has been frequently detected in human breast milk, raising particular concerns about exposure during sensitive developmental windows (Johnson-Restrepo et al. 2007; Zhang et al. 2017). Experimental studies have demonstrated that developmental BDE-99 exposure can disrupt thyroid hormone homeostasis and induce persistent neurobehavioral alterations, while epidemiological studies have associated early-life PBDE exposure with adverse neurodevelopmental outcomes (Blanco et al. 2013; Gascon et al. 2011; Viberg et al. 2004). Collectively, these findings underscore the continued environmental health relevance of legacy PBDEs and the importance of investigating the long-term biological consequences of early-life BDE-99 exposure.

The gut microbiome is a complex and dynamic microbial ecosystem that plays essential roles in host metabolism, nutrient utilization, intestinal barrier maintenance, immune system development, and protection against pathogens (Geuking et al. 2014; Pickard et al. 2017; Rescigno 2014). Through continuous interactions with intestinal epithelial and immune cells, gut microorganisms regulate both local mucosal homeostasis and systemic physiological processes. Importantly, the gut microbiome also contributes to xenobiotic metabolism by directly transforming dietary compounds, pharmaceuticals, and environmental chemicals, as well as indirectly modulating host drug-metabolizing enzymes, transporters, and xenobiotic-sensing pathways (Collins and Patterson 2020; Koppel et al. 2017). Conversely, environmental toxicants can alter gut microbial community composition, diversity, and metabolic functions, potentially influencing host susceptibility to chemical exposures. Such bidirectional interactions have emerged as an important consideration in environmental toxicology, as microbiome-mediated changes in chemical biotransformation, intestinal barrier integrity, and microbial metabolite production may modify toxicant disposition and host molecular responses (Claus et al. 2016; Tsiaoussis et al. 2019). Furthermore, because microbial colonization during early life is critical for intestinal immune maturation, disruption of the developing gut microbiome by environmental exposures may have lasting consequences for host physiology (Chung et al. 2012; Gensollen et al. 2016).

Accumulating experimental evidence demonstrates that PBDEs can perturb gut microbial communities and their interactions with host metabolic pathways. Our previous studies demonstrated that gut microbial status modifies hepatic drug-processing gene expression and the metabolic disposition of BDE-47 and BDE-99, highlighting the importance of host-microbiome interactions in PBDE biotransformation (Li et al. 2017). Furthermore, short-term exposure to BDE-47 or BDE-99 in adult male mice significantly decreased gut microbial α-diversity, altered the abundance of numerous bacterial species, and was associated with changes in microbial bile acid metabolism and host intestinal bile acid transport (Li et al. 2018). Importantly, developmental PBDE exposure may produce microbial alterations that persist long after the initial exposure. Maternal exposure to BDE-47 was shown to cause persistent changes in offspring gut microbial composition and microbial metabolites in adulthood (Gomez et al. 2021). Similarly, our comparative study of neonatal exposure to BDE-99, bisphenol A (BPA), and polychlorinated biphenyls (PCBs) identified persistent, chemical-specific alterations in gut microbial communities associated with hepatic transcriptional and metabolic changes in young adult mice (Lim et al. 2021). More recently, we demonstrated that neonatal BDE-99 exposure produced persistent gut microbial dysbiosis at 15 months of age, accompanied by altered intestinal tight-junction gene expression and hepatic inflammatory signatures. Notably, transplantation of microbiota from BDE-99-exposed donors into germ-free mice decreased intestinal tight-junction transcripts and increased selected proinflammatory cytokine transcripts, providing experimental evidence that exposure-associated microbial communities can influence intestinal host responses (Lim et al. 2024). Collectively, these studies suggest the gut microbiome as both a target and a potential modifier of PBDE-associated toxicity. However, the extent to which persistent alterations in gut microbial communities contribute to long-term intestinal transcriptional responses following neonatal BDE-99 exposure remains poorly understood.

In addition to the gut microbiome, the intestinal host tissue plays a critical role in maintaining gastrointestinal homeostasis and mediating responses to environmental exposures. As a major interface between the external environment, resident gut microbiota, and host, the intestine serves essential functions in nutrient absorption, epithelial barrier integrity, mucosal immunity, and xenobiotic disposition (Allaire et al. 2018; Peterson and Artis 2014). Beyond providing a physical barrier, intestinal epithelial cells actively sense microbial and environmental signals and coordinate interactions with underlying immune cells to maintain intestinal homeostasis. Through the production of mucus, antimicrobial peptides, cytokines, and other immune mediators, the intestinal mucosa regulates host–microbial interactions and supports both innate and adaptive immune responses (Maldonado-Contreras and McCormick 2011; Soderholm and Pedicord 2019). Importantly, the intestine is also a major extrahepatic site of xenobiotic metabolism, expressing Phase I drug-metabolizing enzymes, including cytochrome P450s, Phase II conjugating enzymes, such as UDP-glucuronosyltransferases, and membrane transporters that collectively influence the absorption, biotransformation, and systemic availability of orally ingested compounds (Ritter 2007; Thelen and Dressman 2009; Xie et al. 2016). These host metabolic and immune pathways are closely interconnected with the gut microbiome, which can directly metabolize xenobiotics and indirectly regulate host drug-processing genes and immune signaling (Collins and Patterson 2020). Within the Developmental Origins of Health and Disease (DOHaD) framework, disruption of these host-microbial interactions by environmental toxicants during critical developmental windows may contribute to persistent alterations in intestinal physiology later in life. Therefore, characterizing both gut microbial changes and intestinal host transcriptional responses is essential for understanding the long-term consequences of developmental BDE-99 exposure and distinguishing direct toxicant-associated effects from microbiota-associated mechanisms.

Therefore, the present study was designed to address the knowledge gap regarding whether early-life BDE-99 exposure induces persistent intestinal transcriptional alterations and to what extent these changes are mediated by the gut microbiota. We hypothesized that neonatal BDE-99 exposure produces long-lasting changes in intestinal immune- and xenobiotic-processing gene expression, some of which can be reproduced through transplantation of exposure-associated gut microbiota.

## MATERIALS AND METHODS

### Chemicals

2,2′,4,4′,5-Pentabromodiphenyl ether (BDE-99; CAS No. 60348-60-9) was purchased from AccuStandard, Inc. (New Haven, CT, USA). Corn oil was obtained from Sigma-Aldrich (St. Louis, MO, USA). BDE-99 and corn oil preparations were filtered using a 0.22-μm Millipore Express Plus membrane filter (EMD Millipore, Temecula, CA, USA).

### Animals and exposures

The study was approved by the University of Washington Institutional Animal Care and Use Committee. All mice used in this study were housed according to the Association for Assessment and Accreditation of Laboratory Animal Care International guidelines. From Jackson Laboratory (Bay Harbor, Maine), eight-week-old specific pathogen-free C57BL/6J mice were purchased and housed for at least 3 breeding generations at the University of Washington. The mice were housed in standard air-filtered cages using autoclaved bedding (autoclaved Enrich-N’Pure, Andersons, Maumee, Ohio) and had access to nonacidified autoclaved water, as well as standard rodent chow (LabDiet No. 5021 for breeding pairs or to LabDiet No. 5010 for weaned pups) (LabDiet, St Louis, Missouri).

As illustrated in **Figure 1**, conventional male mouse pups received supralingual administration of BDE-99 or vehicle during early postnatal development (postnatal days [PND] 2-4) as we described previously (Lim et al. 2024). Male pups were selected based on our previous findings demonstrating greater susceptibility to BDE-99-induced developmental reprogramming and toxicity within the gut-liver axis compared with female pups, highlighting sex as an important modifier of BDE-99 toxicity (Lim et al. 2021). At 15 months of age, intestinal contents were collected from the exposed offspring and used as donor material for fecal microbiome transplant (FMT). Large intestinal microbiota from vehicle- and BDE-99-exposed donors were transplanted into 30-day-old germ-free (GF) recipient mice, generating vehicle-FMT and BDE-99-FMT groups, respectively. The exGF recipients were maintained for 30 days following transplantation to allow microbial colonization, after which large-intestinal (colonic) tissues were collected for host transcriptomic analysis.

**Figure 1.**
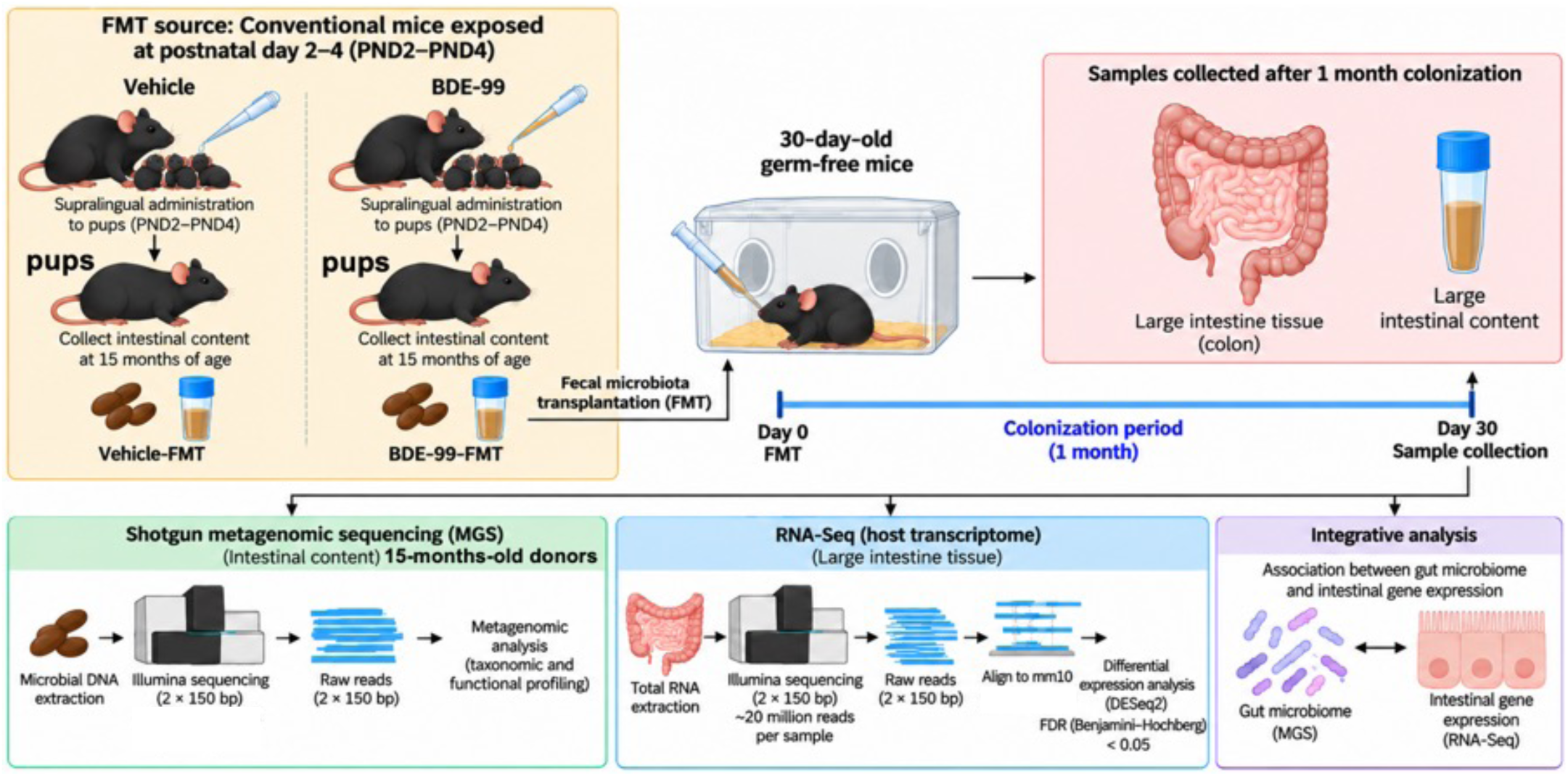
Experimental design and multi-omics workflow to investigate persistent intestinal transcriptional responses to early-life BDE-99 exposure and gut microbiota transplantation. Conventional male mouse pups received supralingual administration of BDE-99 or vehicle during postnatal days 2-4 (PND2-PND4). At 15 months of age, large-intestinal contents were collected from vehicle- and BDE-99-exposed mice for fecal microbiota transplantation (FMT) into 30-day-old germ-free recipient mice, generating vehicle-FMT and BDE-99-FMT groups, respectively. Following 30 days of microbial colonization, large-intestinal tissues and contents were collected from FMT recipients. Metagenomic shotgun sequencing (MGS; Illumina paired-end, 2 × 150 bp; approximately 2 million reads per sample) was performed exclusively on large-intestinal contents from 15-month-old donor mice to characterize gut microbial taxonomic composition and functional potential. Bulk RNA sequencing (RNA-seq; Illumina paired-end, 2 × 150 bp; approximately 20 million reads per sample) was performed on large-intestinal tissues from both conventional donor mice and FMT recipients. RNA-seq reads were aligned to the mouse reference genome (mm10) using HISAT2 v2.2.1; read counting was performed using featureCounts v2.1.1. Differential gene expression was analyzed using DESeq2 with FDR-BH < 0.05. Integrated microbiome-transcriptome analyses were performed to explore associations between gut bacterial species and intestinal gene expression. Generative AI was used solely to assist in creating and refining illustrative elements of the experimental workflow and was not used to generate, modify, or analyze experimental data. All AI-assisted illustrations were reviewed for scientific accuracy by the authors.

### Metagenomic shotgun sequencing

Metagenomic shotgun sequencing (MGS) was performed on DNA extracted from large intestinal contents of vehicle and neonatal BDE-99 exposed conventional mice at 15 months of age using Illumina paired-end sequencing (2 × 150 bp; approximately 2 million reads per sample) to characterize gut microbial taxonomic composition and functional potential (Diversigen, New Brighton, Minnesota). DNA sequences were aligned to a curated database containing all representative genomes in RefSeq for bacteria with additional manually curated mouse-specific Metagenomically Assembled Genomes (MAGs) and cell-cultured genomes. Only high-quality MAGs (Completeness>90% and Contamination<5% via checkm) were considered. Alignments were made at 97% identity against all reference genomes. Every input sequence was compared with every reference sequence in the Diversigen DivDB-Mouse database using fully gapped alignment with BURST. Ties were broken by minimizing the overall number of unique Operational Taxonomic Units (OTUs). For taxonomy assignment, each input sequence was assigned the lowest common ancestor that was consistent across at least 80% of all reference sequences tied for best hit. Taxonomies are based on the Genome Taxonomy Database (GTDB r95). Samples with fewer than 10 000 sequences were discarded. OTUs accounting for less than one-millionth of all strain-level markers and those with <0.01% of their unique genome regions covered (and less than 0.1% of the whole genome) at the species level were discarded. Statistical testing for all count data was analyzed using ANCOM-BC2 (Lin and Peddada 2024) with FDR-BH < 0.05.

### Total RNA Isolation

Total RNA was isolated from the large intestine using RNA-Bee (Tel-Test Inc., Friendswood, Texas), as previously described (Li et al., 2017). RNA concentrations were quantified using a NanoDrop 1000 Spectrophotometer (Thermo Scientific, Waltham, Massachusetts) at 260nm. The integrity of total RNA samples was evaluated by formaldehyde-agarose gel electrophoresis with visualization of 18S and 28S rRNA bands under UV light, and confirmed by an Agilent Analyzer. Samples with an RNA integrity value (RIN) above 7 were subjected for RNA sequencing.

### RNA Sequencing and Data Analysis

Samples were sent to Novogene for RNA sequencing. The raw data was aligned using a terminal and read into R-studio version 4.4.1 for further analysis. Gene ontology enrichment was done using the topGO (v.2.56.0) package using all detected genes as the background. Venn diagrams were done using the VennDiagram (v.1.7.3) and plots using ggplot2 (v.3.5.1).

In parallel, total RNA was extracted from colonic tissues and subjected to bulk RNA sequencing (2 × 150 bp; approximately 20 million reads per sample). RNA-seq reads were aligned to the mouse reference genome (mm10) using hisat2 v 2.2.1 (Kim et al. 2019) and read counts were generated using featureCounts v 2.1.1 (Liao et al. 2014). Differential gene expression was analyzed using DESeq2 with a false discovery rate (FDR)-adjusted *P* value < 0.05. Finally, integrated microbiome-transcriptome analyses were conducted using (R stats package v 4.5.1) to investigate associations between gut bacterial species and intestinal gene expression, with particular emphasis on transcriptional signatures shared between direct BDE-99 exposure and BDE-99-associated FMT. Correlation results were visualized using ComplexHeatmap v 2.25.2 (Gu et al. 2016) in R.

### Reactome Pathway Enrichment Analysis

Reactome pathway enrichment analysis was performed using Enrichr and the Reactome 2024 database to characterize shared and distinct intestinal transcriptional responses following direct BDE-99 exposure and BDE-99-associated FMT. Differentially expressed genes (DEGs; DESeq2, FDR-adjusted *P* < 0.05) were categorized according to their direction and significance across the two comparisons. Genes concordantly downregulated in both comparisons were analyzed to identify shared transcriptional pathways. To characterize distinct responses, genes exclusively differentially expressed in each comparison were combined with shared DEGs exhibiting discordant directions of regulation, and the resulting upregulated and downregulated gene sets were analyzed separately. Pathway enrichment was assessed using Enrichr’s overrepresentation analysis, with enrichment significance reported as nominal *P* values and corrected for multiple testing using the Benjamini–Hochberg false discovery rate (FDR) procedure. Pathways with FDR-adjusted *P* < 0.05 were considered statistically significant. Enrichment results were visualized as −log10(nominal *P* value).

### Integrated microbiome-transcriptome correlation analysis

Integrated microbiome-transcriptome correlation analysis was performed to investigate associations between gut bacterial species abundances and intestinal immune-related gene expression. Correlations were calculated using Spearman correlation implemented in the R package (v4.5.1), using differentially regulated taxa by BDE-99 and the 37 concordantly regulated DEGs shared between the BDE-99 vs. vehicle and BDE-99-FMT vs. vehicle-FMT comparisons. Correlation *P* values were adjusted for multiple testing using the Benjamini–Hochberg procedure, with FDR-adjusted *P* < 0.10 considered statistically significant. Correlation matrices were visualized with colors indicating positive or negative associations, circle sizes representing the absolute correlation coefficients, and blue squares indicating statistically significant correlations.

## RESULTS

### Direct BDE-99 exposure in neonatal period induced persistent alterations in intestinal metabolic and immune-related transcriptional signatures at older adulthood

To investigate the long-term effects of direct early-life BDE-99 exposure on intestinal gene expression, we compared RNA-seq profiles of large-intestinal tissues from BDE-99-exposed male mouse pups with those from vehicle-treated controls at 15 months of age. Principal component analysis (PCA) revealed distinct transcriptional profiles between the two groups, with principal components 1 and 2 explaining 29.3% and 21.3% of the total variance, respectively (**Figure 2A**).

**Figure 2.**
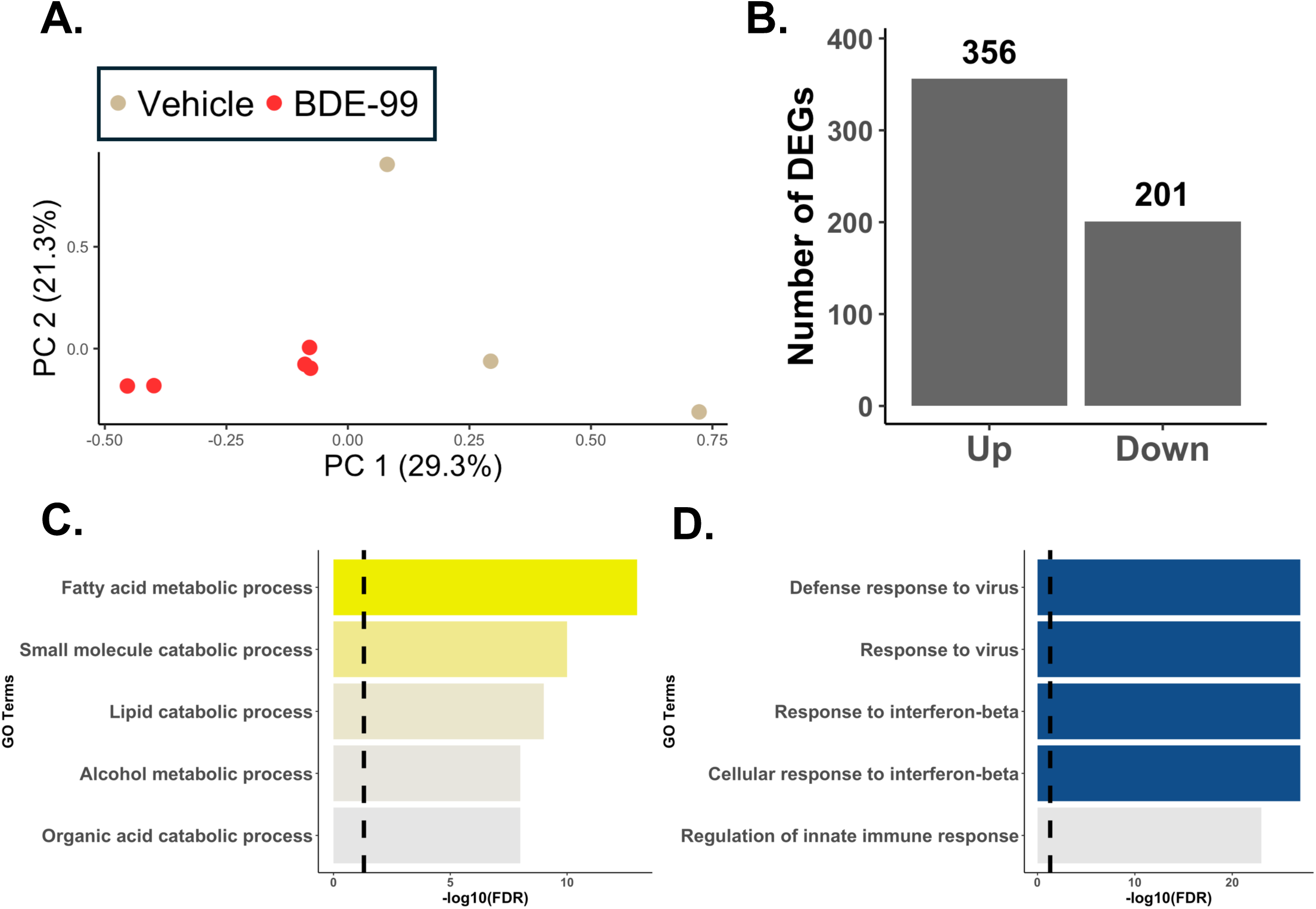
Early-life BDE-99 exposure is associated with persistent alterations in intestinal metabolic and immune-related transcriptional pathways. **(A)** Principal component analysis of intestinal RNA-seq data from adult mice exposed to BDE-99 or vehicle during early postnatal development. Percentages of variance explained by the first two principal components are indicated. **(B)** Numbers of significantly upregulated and downregulated differentially expressed genes (DEGs) identified using DESeq2 (FDR-adjusted *P* < 0.05). **(C)** Gene Ontology (GO) biological process enrichment analysis of genes upregulated in the large intestine of 15-month-old male mice following neonatal BDE-99 exposure compared with vehicle controls. The five displayed enriched processes include fatty acid metabolic process, small molecule catabolic process, lipid catabolic process, alcohol metabolic process, and organic acid catabolic process. Bars represent enrichment significance expressed as −log10(FDR-adjusted *P* value), with the dashed vertical line indicating the FDR-adjusted *P* = 0.05 significance threshold. **(D)** GO enrichment analysis of downregulated genes, highlighting responses to viruses, interferon-β-associated processes, and regulation of innate immune-related pathways. Horizontal bars represent enrichment significance as -log10(false discovery rate [FDR]).

Differential gene expression analysis using DESeq2 (FDR-adjusted *P* < 0.05) identified 557 differentially expressed genes (DEGs) in the direct BDE-99 exposure group compared with vehicle controls, including 356 upregulated and 201 downregulated genes (**Figure 2B**). Gene Ontology biological process enrichment analysis revealed distinct functional signatures among upregulated and downregulated genes. Genes upregulated following neonatal BDE-99 exposure were predominantly enriched in metabolic processes, including fatty acid metabolic process, small molecule catabolic process, lipid catabolic process, alcohol metabolic process, and organic acid catabolic process (**Figure 2C**). Conversely, genes downregulated by direct BDE-99 exposure were strongly enriched in immune-related pathways, particularly responses to viruses, defense responses to viruses, cellular responses to interferon-β, and regulation of innate immune responses and viral processes (**Figure 2D**).

Collectively, these findings indicate that direct BDE-99 exposure during early postnatal development is associated with persistent intestinal transcriptional alterations in older adulthood, characterized by increased expression of genes involved in energy and lipid metabolism and decreased expression of genes associated with interferon signaling and antiviral defense.

### BDE-99-associated gut microbiota transplantation induced distinct intestinal transcriptional alterations

To investigate whether gut microbiota from BDE-99-exposed mice could transmit intestinal transcriptional alterations to unexposed hosts, we compared intestinal RNA-Seq profiles between GF mice receiving FMT from BDE-99-exposed donors (BDE-99-FMT) and those receiving microbiota from vehicle-exposed donors (vehicle-FMT). PCA revealed differences in intestinal transcriptional profiles between the two recipient groups, with principal components 1 and 2 explaining 25.5% and 21.3% of the total variance, respectively (**Figure 3A**). Differential gene expression analysis using DESeq2 (FDR-adjusted P < 0.05) identified 142 DEGs, including 48 upregulated and 94 downregulated genes, in the BDE-99-FMT group relative to vehicle-FMT controls (**Figure 3B**).

**Figure 3.**
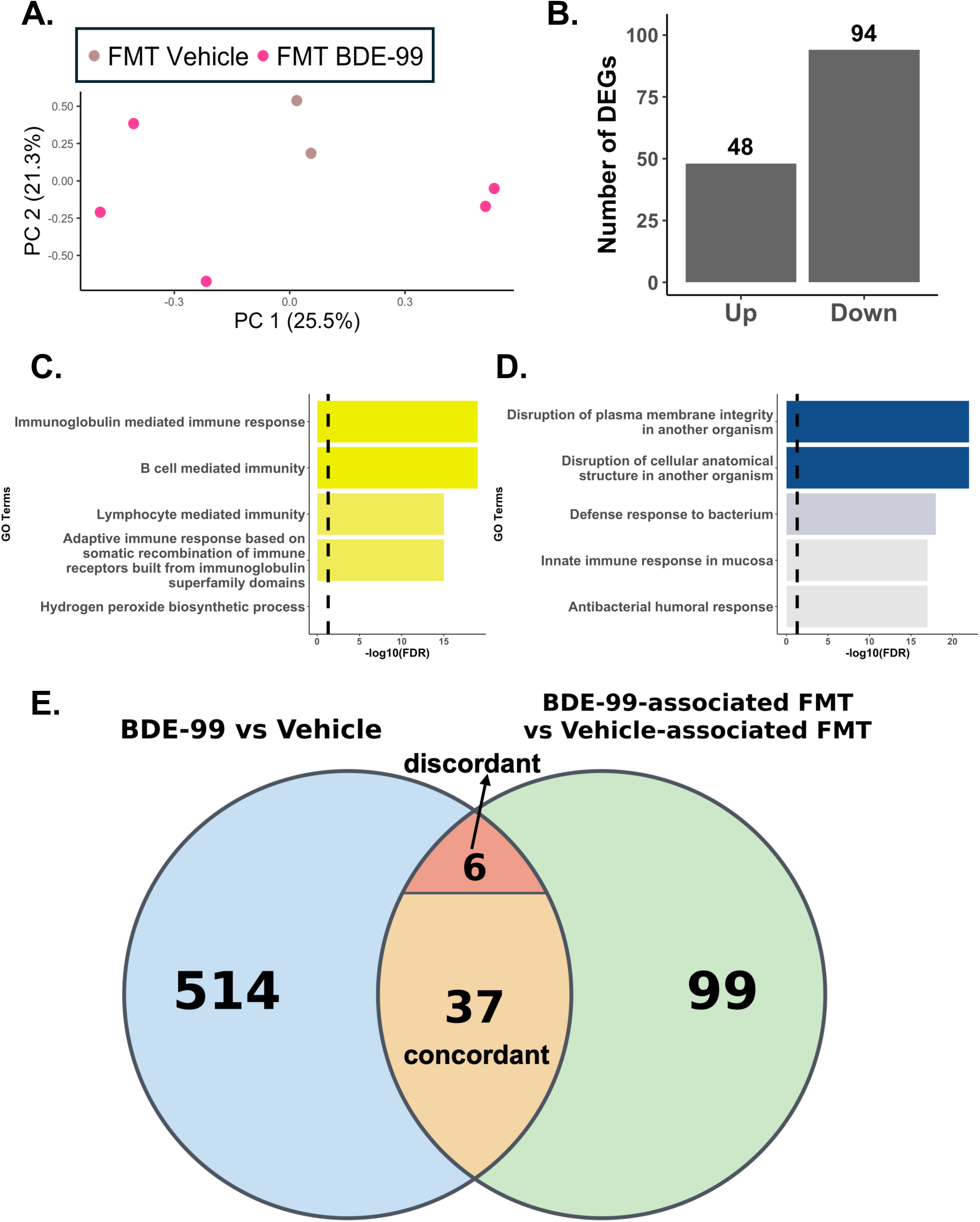
BDE-99-associated gut microbiota transplantation alters intestinal gene expression and partially recapitulates direct BDE-99 exposure-associated transcriptional signatures. **(A)** PCA of intestinal RNA-seq data from germ-free mice colonized with microbiota from vehicle-exposed (vehicle-FMT) or BDE-99-exposed (BDE-99-FMT) donors. **(B)** Numbers of significantly upregulated and downregulated DEGs in BDE-99-FMT recipients relative to vehicle-FMT recipients (DESeq2, FDR-adjusted *P* < 0.05). **(C)** GO biological process enrichment analysis of upregulated genes, highlighting immunoglobulin-related processes, B-cell-associated pathways, and lymphocyte-related transcriptional programs. **(D)** GO enrichment analysis of downregulated genes, including antimicrobial defense, responses to bacteria, and mucosal immune-related processes. Bars in C and D represent −log10(FDR). **(E)** Venn diagram comparing DEGs identified following direct BDE-99 exposure and BDE-99-associated FMT. Among the DEGs, 514 were unique to direct exposure, 99 were unique to FMT, and 43 were shared. Of the shared DEGs, 37 were concordantly regulated and six exhibited opposite directions of expression change.

Gene Ontology (GO) biological process enrichment analysis revealed distinct immune-related transcriptional signatures associated with BDE-99-FMT. Upregulated genes were predominantly enriched in immunoglobulin-mediated immune response, B-cell-mediated immunity, lymphocyte-mediated immunity, and adaptive immune responses involving somatic recombination of immunoglobulin superfamily receptors (**Figure 3C**). Conversely, downregulated genes were enriched in pathways associated with disruption of plasma membrane integrity and cellular anatomical structures in other organisms, defense responses to bacteria, innate immune responses in mucosa, and antibacterial humoral responses (**Figure 3D**). Collectively, these findings suggest that transplantation of BDE-99-associated gut microbiota alters intestinal immune-related transcriptional programs, characterized by increased expression of genes associated with adaptive immunity and decreased expression of genes involved in antibacterial and mucosal innate immune defense.

To determine the extent to which microbiota transplantation recapitulated the intestinal transcriptional effects of direct BDE-99 exposure, we compared DEGs identified in the BDE-99 over vehicle and BDE-99-FMT over vehicle-FMT comparisons. Of the 557 DEGs associated with direct BDE-99 exposure and 142 DEGs associated with BDE-99-FMT, 43 genes were shared between the two comparisons, whereas 514 and 99 genes were unique to direct exposure and FMT, respectively. Among the shared genes, 37 exhibited concordant directions of regulation, while six were discordantly regulated (**Figure 3E**).

Collectively, these findings demonstrate that transplantation of gut microbiota from BDE-99-exposed donors partially recapitulated the intestinal transcriptional alterations associated with direct early-life BDE-99 exposure. Shared transcriptional signatures were characterized by increased expression of immunoglobulin-related genes and decreased expression of genes associated with interferon signaling and antiviral responses. In contrast, BDE-99-associated FMT exhibited distinct alterations in mucosal immune-related and antimicrobial defense pathways. These findings suggest that exposure-associated gut microbiota contribute to persistent intestinal immune-related transcriptional changes following developmental BDE-99 exposure, while also eliciting distinct host molecular responses.

### Direct BDE-99 exposure and BDE-99-associated FMT concordantly upregulated intestinal immunoglobulin variable-region genes

To further characterize the intestinal transcriptional signatures shared between direct BDE-99 exposure and BDE-99-associated FMT, we examined genes concordantly upregulated in both comparisons. Notably, all five concordantly upregulated genes were immunoglobulin variable-region genes, including *Ighv9-1, Igkv14-100, Igkv17-127, Igkv4-55,* and *Igkv4-72* (**Figure 4A**). These genes exhibited substantial increases in expression in both comparisons, with log2 fold changes ranging from 1.59 to 5.89 following direct BDE-99 exposure and from 2.82 to 4.56 following BDE-99-associated FMT. Among these genes, *Igkv14-100* exhibited the greatest fold change following direct exposure, whereas *Ighv9-1* showed the greatest fold change following FMT.

**Figure 4.**
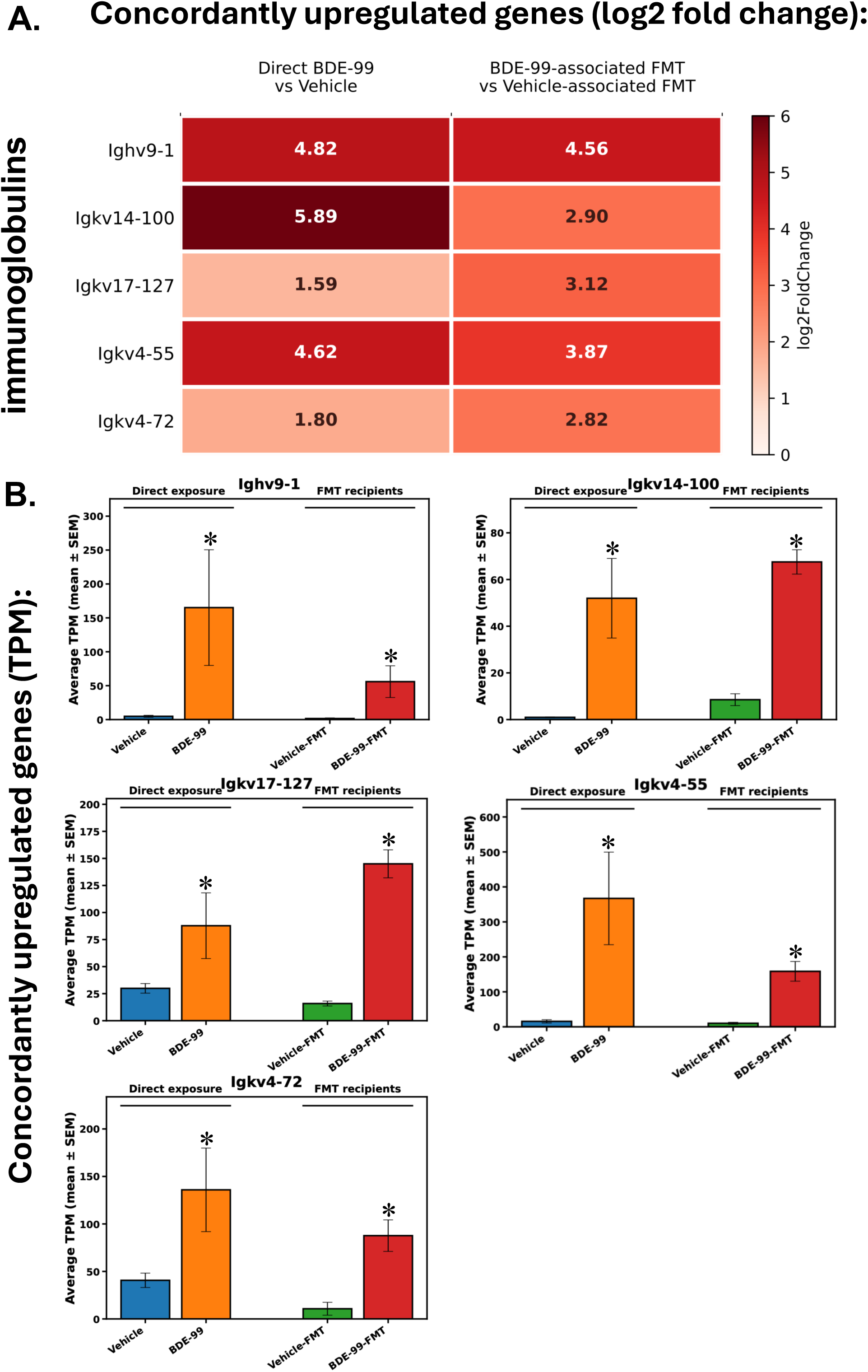
Concordant upregulation of intestinal immunoglobulin variable-region genes following direct BDE-99 exposure and BDE-99-associated FMT. **(A)** Heatmap showing DESeq2-derived log2 fold changes of five immunoglobulin variable-region genes concordantly upregulated following direct BDE-99 exposure and BDE-99-associated FMT relative to their respective controls. Genes include *Ighv9-1, Igkv14-100, Igkv17-127, Igkv4-55,* and *Igkv4-72*. Red color intensity indicates the magnitude of positive log2 fold changes, with numerical values displayed in each cell. **(B)** Normalized transcript abundances of the five genes across vehicle, BDE-99, vehicle-FMT, and BDE-99-FMT groups, expressed as transcripts per million (TPM; mean ± standard error of the mean [SEM]). Asterisks indicate significant differential expression in the corresponding DESeq2 comparisons (FDR-adjusted *P* < 0.05). These findings demonstrate shared increases in intestinal immunoglobulin-related transcript abundance following direct exposure and microbiota transplantation.

Analysis of normalized transcript abundance further confirmed the concordant upregulation of these genes. All 5 immunoglobulin variable-region genes exhibited significantly higher expression in BDE-99-exposed mice than in vehicle controls, with similar increases observed in BDE-99-FMT recipients compared with vehicle-FMT recipients (DESeq2, FDR-adjusted *P* < 0.05; **Figure 4B**). Although the magnitude of induction varied across individual genes and experimental groups, the consistent direction of change suggests that transplantation of BDE-99-associated gut microbiota partially recapitulates the immunoglobulin-related intestinal transcriptional signature observed following direct early-life exposure.

Collectively, these findings identified immunoglobulin variable-region gene expression as a prominent shared intestinal transcriptional response to direct BDE-99 exposure and BDE-99-associated microbiota transplantation, suggesting a potential contribution of gut microbiota to long-lasting alterations in B-cell-associated intestinal gene expression.

### Direct BDE-99 exposure and BDE-99-associated FMT concordantly downregulated intestinal interferon-associated transcriptional pathways

To further characterize the intestinal transcriptional alterations shared between direct BDE-99 exposure and BDE-99-associated FMT, we examined genes concordantly downregulated in both comparisons. Reactome pathway enrichment analysis revealed a striking enrichment of interferon-associated signaling pathways, with type I interferon (IFN-α/β) signaling representing the most significantly enriched pathway (*P* = 2.69 × 10⁻ ¹O), followed by interferon signaling (*P* = 7.88 × 10⁻ ¹O), cytokine signaling (*P* = 1.18 × 10⁻ O), and antiviral mechanisms involving interferon-stimulated genes (*P* = 4.79 × 10⁻ O). Additional enriched pathways included ISG15-mediated antiviral mechanisms and DDX58/IFIH1-associated interferon signaling (**Figure 5A**). All enriched pathways remained statistically significant after FDR correction (adjusted *P* < 0.05, as illustrated by asterisks). These findings indicate that suppression of interferon-associated transcriptional programs constitutes a prominent molecular signature shared between direct BDE-99 exposure and BDE-99-associated FMT.

**Figure 5.**
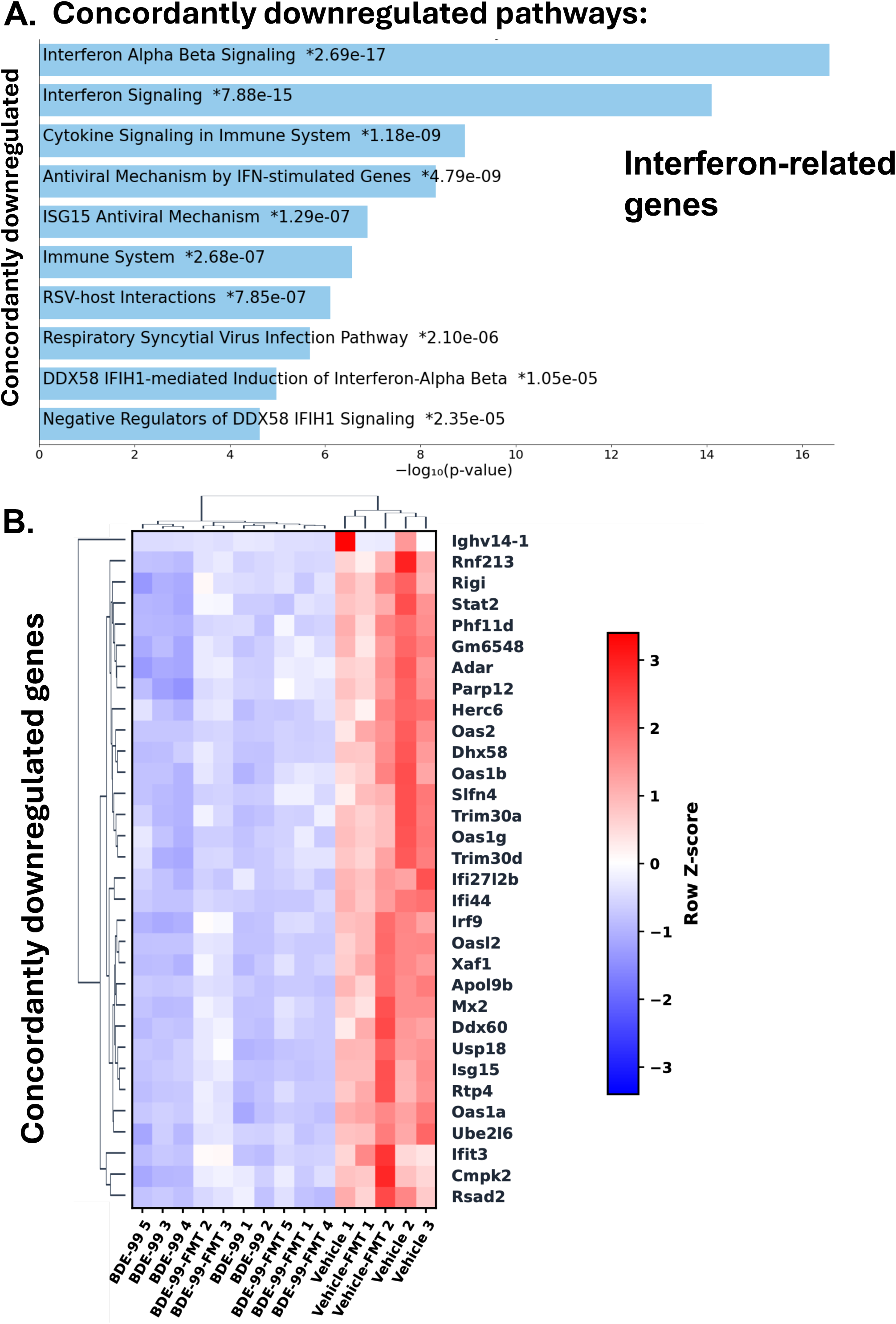
Concordant downregulation of interferon-associated intestinal transcriptional signatures following direct BDE-99 exposure and BDE-99-associated FMT. **(A)** Reactome pathway enrichment analysis of genes concordantly downregulated in both comparisons, highlighting interferon-α/β signaling, interferon signaling, cytokine signaling, interferon-stimulated antiviral pathways, and ISG15-associated mechanisms. Bars represent enrichment significance as −log10(*P* value). **(B)** Two-way hierarchical clustering heatmap of 32 concordantly downregulated genes across individual intestinal RNA-seq samples from vehicle, BDE-99, vehicle-FMT, and BDE-99-FMT groups. TPM-normalized expression values were transformed into row-wise Z-scores, with red representing relatively higher and blue representing relatively lower expression. Gene and sample dendrograms illustrate hierarchical clustering based on transcriptional similarity. The shared downregulated signature includes interferon-associated transcripts such as *Stat2, Irf9, Isg15, Rsad2, Ddx60,* and *Oas* family members. Differential expression was determined using DESeq2 (FDR-adjusted *P* < 0.05).

To visualize these shared transcriptional alterations at individual gene level, we performed unsupervised two-way hierarchical clustering of the 32 concordantly downregulated genes using row-wise Z-score-normalized transcript abundances (**Figure 5B**). Notably, vehicle-FMT exGF recipients were primarily clustered with vehicle-treated conventional mice, whereas BDE-99-associated FMT exGF recipients clustered with directly BDE-99-exposed conventional mice. This clustering pattern indicates that intestinal expression profiles of the concordantly downregulated genes were more similar between groups sharing the BDE-99-associated transcriptional signature, supporting a potential contribution of gut microbiota to these persistent transcriptional alterations. The heatmap further revealed coordinated downregulation of interferon-associated genes in both BDE-99-exposed mice and BDE-99-associated FMT recipients relative to their respective controls. These included key components of interferon signaling, such as *Stat2* and *Irf9*; interferon-stimulated antiviral genes, including *Isg15, Rsad2, Mx2, Ifit3,* and members of the *Oas* family; and genes involved in viral RNA sensing and interferon-associated signaling, including *Rigi, Ddx60,* and *Dhx58*. Together, these findings suggest that transplantation of BDE-99-associated gut microbiota partially recapitulates the long-lasting intestinal interferon-related transcriptional signature observed following direct early-life BDE-99 exposure.

Collectively, these findings identified coordinated downregulation of intestinal interferon signaling and antiviral gene expression as a major shared transcriptional response to direct early-life BDE-99 exposure and transplantation of BDE-99-associated gut microbiota. The partial reproduction of this signature in unexposed FMT recipients suggests that exposure-associated gut microbiota contribute to persistent alterations in intestinal interferon-related transcriptional programs, although the functional consequences for antiviral immunity remain to be determined.

### Direct early-life BDE-99 exposure uniquely alters intestinal metabolic and interferon-associated transcriptional pathways

To identify intestinal transcriptional alterations specifically associated with direct BDE-99 exposure rather than those shared with BDE-99-associated FMT, we performed Reactome pathway enrichment analysis using the differentially expressed genes (DEGs) unique to the BDE-99 versus vehicle comparison. Enrichr analysis revealed distinct functional signatures among the uniquely upregulated and downregulated genes (**Figure 6**).

**Figure 6.**
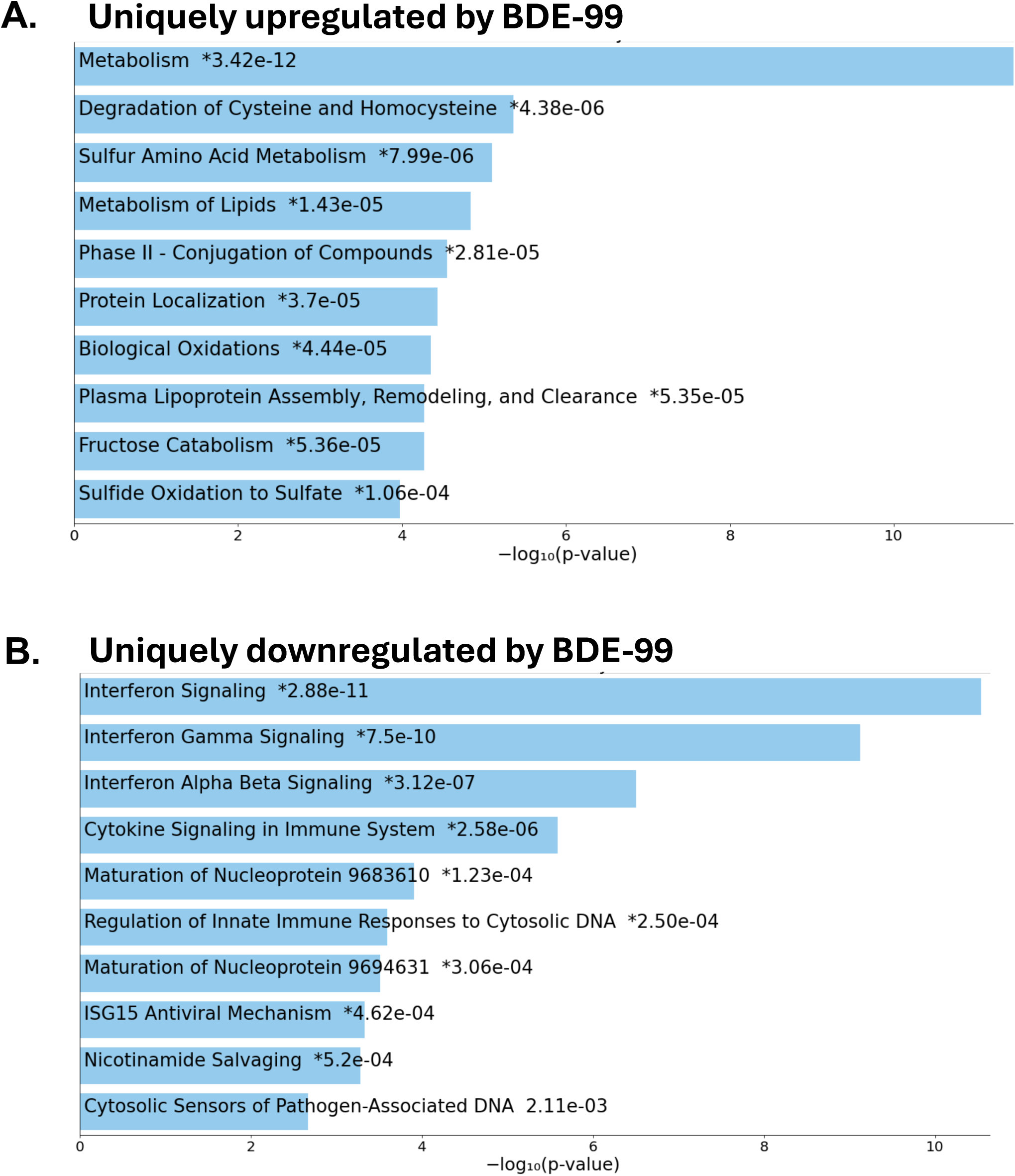
Distinct metabolic and interferon-associated intestinal transcriptional pathways following direct early-life BDE-99 exposure. Reactome pathway enrichment analysis of DEGs uniquely identified in the BDE-99 versus vehicle comparison (DESeq2; FDR-adjusted *P* < 0.05). **(A)** Pathways enriched among uniquely upregulated genes include general metabolism, cysteine and homocysteine degradation, sulfur amino acid metabolism, lipid metabolism, Phase II conjugation, biological oxidation, plasma lipoprotein metabolism, fructose catabolism, and sulfide oxidation. **(B)** Pathways enriched among uniquely downregulated genes include interferon signaling, interferon-γ signaling, interferon-α/β signaling, cytokine signaling, innate immune-related processes, and interferon-stimulated antiviral mechanisms. Horizontal bars represent pathway enrichment significance as −log10(*P* value).

Genes uniquely upregulated by direct BDE-99 exposure were predominantly enriched in metabolic pathways, including general metabolism (*P* = 3.42 × 10⁻ ¹²), cysteine and homocysteine degradation (*P* = 4.38 × 10⁻^12^ ), sulfur amino acid metabolism (*P* = 7.99 × 10⁻ □), and lipid metabolism (*P* = 1.43 × 10⁻□). Additional enriched pathways included Phase II conjugation (*P* = 2.81 × 10⁻□), biological oxidation (*P* = 4.44 × 10⁻ □), lipoprotein metabolism, and sulfide oxidation (**Figure 6A**). These findings suggest that direct early-life BDE-99 exposure is associated with long-lasting alterations in intestinal genes involved in energy metabolism, sulfur-containing compound metabolism, and xenobiotic biotransformation. In contrast, genes uniquely downregulated by direct BDE-99 exposure were strongly enriched in interferon-associated pathways, including interferon signaling (*P* = 2.88 × 10⁻ ¹¹), interferon-γ signaling (*P* = 7.50 × 10⁻ ¹□), interferon-α/β signaling (*P* = 3.12 × 10⁻ □), and cytokine signaling (*P* = 2.58 × 10⁻ □). Additional enriched pathways involved regulation of innate immune responses to cytosolic DNA, ISG15-associated antiviral mechanisms, and cytosolic pathogen-associated DNA sensing (**Figure 6B**). Most of these pathways remained significant after multiple-testing correction (FDR-adjusted P< 0.05), as indicated by asterisks in **Figure 6**.

Collectively, these findings indicate that direct early-life BDE-99 exposure produces distinct, persistent intestinal transcriptional signatures characterized by enrichment of metabolic and xenobiotic-processing pathways among upregulated genes and interferon-associated signaling pathways among downregulated genes. The absence of these genes from the shared DEG set suggests that these transcriptional responses are preferentially associated with direct BDE-99 exposure and are not reproduced at the individual-gene significance threshold by transplantation of BDE-99-associated gut microbiota.

### BDE-99-associated gut microbiota transplantation uniquely altered intestinal antimicrobial defense and metabolic transcriptional pathways

To identify intestinal transcriptional alterations specifically associated with BDE-99-associated FMT, we performed Reactome pathway enrichment analysis using DEGs unique to the BDE-99-associated FMT over vehicle-associated FMT comparison. Enrichr analysis revealed distinct functional signatures among uniquely upregulated and downregulated genes (**Figure 7**). Genes uniquely upregulated following BDE-99-associated FMT were enriched in pathways related to heme scavenging (*P*= 1.67 × 10⁻ ²), thyroxine biosynthesis (*P* = 2.13 × 10⁻ ²), scavenger receptor-mediated ligand uptake (*P* = 2.83 × 10⁻ ²), metabolism of amine-derived hormones (*P* = 3.80 × 10⁻ ²), and retinoid biosynthesis (*P* = 4.63 × 10⁻ ²; **Figure 7A**). However, none of these pathways remained significant after multiple-testing correction (FDR-adjusted *P* ≥ 0.05). In contrast, genes uniquely downregulated following BDE-99-associated FMT exhibited strong enrichment in pathways associated with intestinal antimicrobial defense, particularly α-defensins (*P* = 1.73 × 10⁻ □), defensins (*P* = 1.60 × 10⁻□), and antimicrobial peptides (*P* = 2.16 × 10⁻ □). Additional significantly enriched pathways included angiotensinogen-to-angiotensin metabolism (*P* = 1.93 × 10⁻ □), peptide hormone metabolism (*P* = 6.97 × 10⁻ □), HDL clearance (*P* = 9.40 × 10⁻ □), chylomicron assembly (*P* = 4.19 × 10⁻ □), and dietary cobalamin uptake (*P* = 4.19 × 10⁻ □; **Figure 7B**). These pathways remained significant after FDR correction (adjusted *P* < 0.05), indicating coordinated decreases in intestinal transcripts associated with antimicrobial defense, peptide metabolism, and nutrient and lipid handling.

**Figure 7.**
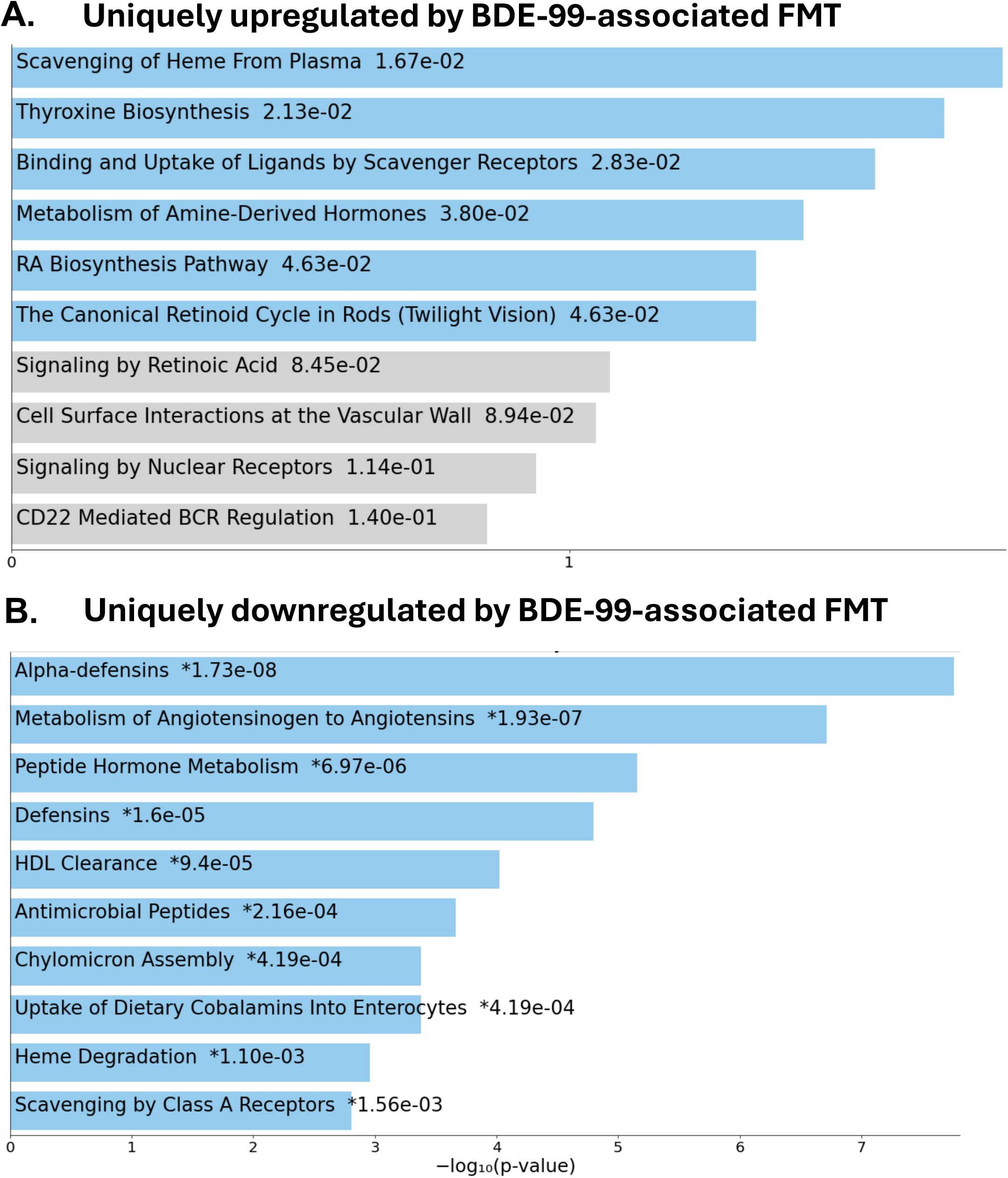
Distinct intestinal transcriptional pathways associated with transplantation of BDE-99-exposed donor microbiota. Reactome pathway enrichment analysis of DEGs uniquely identified in the BDE-99-FMT versus vehicle-FMT comparison (DESeq2; FDR-adjusted *P* < 0.05). **(A)** Pathways enriched among uniquely upregulated genes include heme scavenging, thyroxine biosynthesis, scavenger receptor-mediated ligand uptake, amine-derived hormone metabolism, and retinoid-related pathways. **(B)** Pathways enriched among uniquely downregulated genes include α-defensins, antimicrobial peptides, angiotensinogen and peptide hormone metabolism, HDL clearance, chylomicron assembly, dietary cobalamin uptake, and heme degradation. Horizontal bars represent enrichment significance as −log10(*P* value).

Collectively, these findings identify downregulation of antimicrobial peptide-associated transcriptional pathways as a prominent feature of BDE-99-associated FMT, distinct from the metabolic and interferon-associated signatures preferentially observed following direct BDE-99 exposure. The accompanying changes in nutrient transport and lipid-related pathways further suggest that exposure-associated gut microbiota may influence multiple aspects of intestinal epithelial gene expression, although their functional consequences remain to be determined.

### Direct BDE-99 exposure and BDE-99-associated FMT differentially altered intestinal drug-processing gene Expression

Given the significant enrichment of xenobiotic biotransformation-related pathways, particularly biological oxidation and Phase II conjugation, among genes uniquely upregulated following direct BDE-99 exposure (**Figure 6A**), we next examined individual intestinal drug-processing genes to further characterize these transcriptional alterations. We analyzed the expression patterns of 40 genes involved in Phase I and Phase II biotransformation, transport, and related metabolic processes across the vehicle, BDE-99, vehicle-FMT, and BDE-99-FMT groups (**Figure 8**). Two-way unsupervised hierarchical clustering of group-mean transcript abundances, expressed as transcripts per million (TPM) and transformed into row-wise Z-scores, revealed distinct transcriptional signatures among the experimental groups. Notably, the directly BDE-99-exposed group formed a separate cluster, whereas the vehicle-FMT and BDE-99-FMT groups clustered more closely together, suggesting that direct BDE-99 exposure produced a more pronounced intestinal drug-processing transcriptional signature than microbiota transplantation.

**Figure 8.**
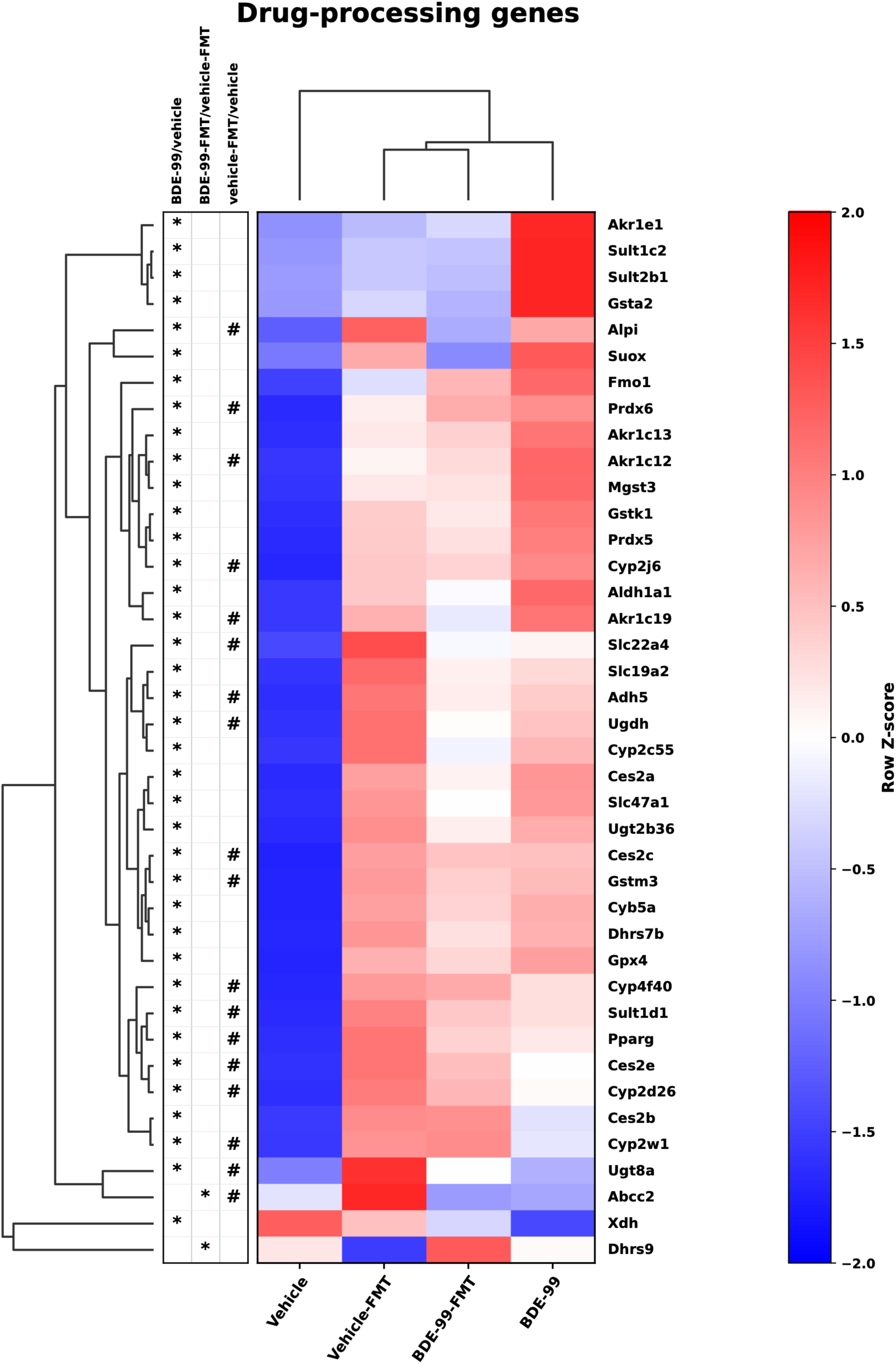
Distinct intestinal drug-processing gene expression signatures following direct BDE-99 exposure and BDE-99-associated FMT. Two-way hierarchical clustering heatmap showing 40 intestinal drug-processing genes. Mean TPM values were calculated for the vehicle, BDE-99, vehicle-FMT, and BDE-99-FMT groups and transformed into row-wise Z-scores. Red represents relatively higher expression, and blue represents relatively lower expression. Dendrograms depict hierarchical clustering of genes and experimental groups. Statistical annotation columns represent DESeq2 comparisons between BDE-99 and vehicle, BDE-99-FMT and vehicle-FMT, and vehicle-FMT and vehicle. Asterisks (*) indicate significant differential expression in the corresponding BDE-99 exposure or FMT comparisons, whereas hash symbols (#) indicate significant basal differences between vehicle-FMT and vehicle groups (FDR-adjusted *P* < 0.05). The heatmap illustrates distinct intestinal drug-processing gene expression profiles associated with direct BDE-99 exposure, BDE-99-associated FMT, and baseline differences between conventional and FMT recipient mice.

At the individual gene level, direct BDE-99 exposure was associated with increased expression of numerous genes encoding Phase I biotransformation enzymes, including cytochrome P450 enzymes (*Cyp2j6, Cyp2c55, Cyp4f40,* and *Cyp2d26*), flavin-containing monooxygenase (*Fmo1*), alcohol and aldehyde dehydrogenases (*Adh5* and *Aldh1a1*), and carboxylesterases (*Ces2a, Ces2b, Ces2c,* and *Ces2e*). Genes encoding aldo-keto reductases (*Akr1c12, Akr1c13,* and *Akr1c19*) also exhibited elevated expression. In addition, several Phase II conjugation-related genes, including glutathione *S*-transferases (*Gstk1, Gstm3,* and *Mgst3*) and sulfotransferases (*Sult1d1*), showed higher expression following direct BDE-99 exposure. Together, these patterns suggest persistent transcriptional alterations in intestinal oxidation, reduction, hydrolysis, and conjugation pathways following early-life BDE-99 exposure.

Interestingly, a distinct subset of drug metabolizing enzymes, including *Akr1e1, Sult1c2, Sult2b1,* and *Gsta2*, exhibited a different expression pattern, characterized by relatively higher transcript abundance in the directly BDE-99-exposed group compared with the other experimental groups. In contrast, *Xdh* (xanthine dehydrogenase – important for purine metabolism and oxidative stress) exhibited relatively lower expression following direct BDE-99 exposure, highlighting heterogeneity in the intestinal transcriptional responses of individual drug-processing enzymes. These findings indicate that BDE-99-associated alterations in intestinal xenobiotic-processing gene expression are gene-specific, instead of being uniformly up-regulated across all metabolic pathways.

In addition to drug-metabolizing enzymes, direct BDE-99 exposure altered the intestinal expression of several membrane transporters involved in xenobiotic disposition and solute transport. Notably, *Slc22a4* (OCTN1), an organic cation transporter involved in the uptake of selected endogenous and exogenous compounds, and *Slc47a1* (MATE1), a transporter involved in organic cation efflux, exhibited higher transcript abundance following direct BDE-99 exposure.

Compared with direct BDE-99 exposure, transplantation of BDE-99-associated microbiota produced a more limited drug-processing transcriptional response. Most genes exhibited relatively similar expression profiles between vehicle-FMT and BDE-99-FMT recipients, although selected genes, including *Abcc2 (Mrp2,* an ATP-binding cassette efflux transporter involved in the transport of conjugated metabolites and other organic anions) and *Dhrs9 (dehydrogenase/reductase 9)*, showed significant FMT-associated differences. Furthermore, several genes displayed significant basal expression differences between vehicle-FMT recipients and conventional vehicle-treated mice (DESeq2, FDR-adjusted *P* < 0.05), suggesting that differences in microbial colonization history and experimental conditions may contribute to the intestinal expression of drug-processing genes independently of BDE-99 exposure. Collectively, these findings extend the pathway enrichment results by demonstrating that direct early-life BDE-99 exposure is associated with persistent, gene-specific alterations in intestinal xenobiotic biotransformation. In contrast, BDE-99-associated FMT recapitulated relatively few of these drug-processing transcriptional changes, suggesting that the long-term intestinal effects of direct chemical exposure on drug-processing gene expression are not fully reproduced by transplantation of exposure-associated gut microbiota.

### Gut microbial species exhibited distinct associations with intestinal immunoglobulin- and interferon-related transcriptional signatures

To explore potential relationships between gut microbial composition and intestinal transcriptional alterations associated with BDE-99 exposure, we examined correlations between bacterial species abundances and intestinal gene expression, focusing on immunoglobulin-related and interferon-associated transcripts (**Figure 9**). The correlation analysis revealed distinct, often opposing patterns of association across bacterial species, suggesting that different microbial taxa may be linked to specific intestinal transcriptional signatures. Notably, several bacterial species, including *Bacteroides congensis*, *Anaerotignum lactatifermentans*, *Anaerostipes hadrus*, *Faecalimonas nexilis*, and *Mediterraneibacter lactaris*, exhibited predominantly positive correlations with immunoglobulin-related transcripts but negative correlations with multiple interferon-associated genes. Conversely, *Parvibacter caecicola*, *Duncaniella muris*, *Blautia obeum*, *Dorea longicatena*, *Eisenbergiella tayi*, and *Anaerotruncus colihominis* displayed the opposite pattern, showing predominantly negative correlations with immunoglobulin-related genes and positive correlations with interferon-associated transcripts. Similar positive associations with interferon-related genes were observed for *Akkermansia muciniphila* and several other intestinal bacterial species.

**Figure 9.**
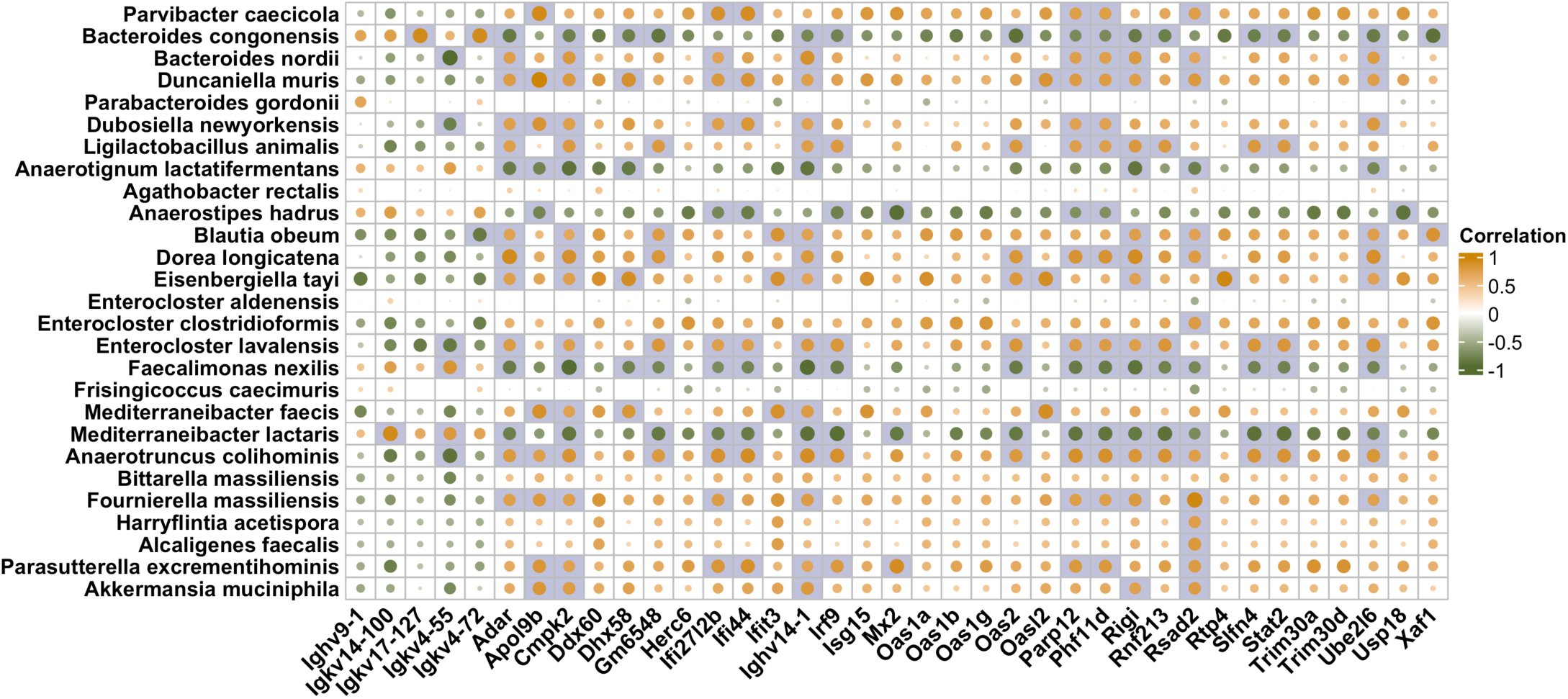
Correlations between significantly altered gut bacterial species and concordantly regulated intestinal genes following direct BDE-99 exposure and BDE-99-associated fecal microbiota transplantation (FMT). MGS was performed exclusively on large-intestinal contents collected from 15-month-old conventional male mice neonatally exposed to BDE-99 or vehicle. All bacterial species included in the analysis were significantly differentially abundant between BDE-99-exposed and vehicle-treated donors (ANCOM-BC2; FDR-adjusted *P* < 0.05). The 37 intestinal genes selected for correlation analysis were concordantly regulated in both comparisons: BDE-99 vs. vehicle and BDE-99-FMT vs. vehicle-FMT, comprising five upregulated immunoglobulin variable-region genes and 32 downregulated genes predominantly associated with interferon signaling and antiviral responses. Yellow and green circles indicate positive and negative correlations, respectively, with circle size representing the magnitude of the correlation coefficient. Blue squares indicate statistically significant correlations (FDR-adjusted *P* < 0.10).

These opposing associations were particularly apparent among genes involved in interferon signaling and antiviral transcriptional responses, including *Stat2, Irf9, Isg15, Rsad2,* and members of the *Oas* family. The coordinated correlation patterns across multiple functionally related genes suggest that intestinal microbial community composition may be associated with broader host transcriptional programs rather than isolated gene-specific responses. Collectively, these exploratory findings suggest that distinct gut bacterial taxa are associated with opposing intestinal immunoglobulin-related and interferon-associated transcriptional signatures, providing potential links between gut microbial community composition and the shared host gene expression alterations observed following direct BDE-99 exposure and BDE-99-associated FMT.

Future mechanistic studies involving targeted bacterial colonization of germ-free mice, defined microbial consortia, and microbial metabolomic profiling, coupled with intestinal transcriptomic and cytokine assays, are needed to establish whether specific bacterial taxa or their metabolites directly modulate intestinal interferon-associated and immunoglobulin-related transcriptional pathways.

## DISCUSSION

Taken together, our findings demonstrated that early-life BDE-99 exposure is associated with long-lasting alterations in intestinal metabolic and immune-related transcriptional programs, a subset of which can be recapitulated through transplantation of exposure-associated gut microbiota (**Figure 10**). Notably, direct BDE-99 exposure and BDE-99-associated FMT shared distinct intestinal transcriptional signatures characterized by coordinated downregulation of interferon signaling and antiviral response genes, alongside upregulation of immunoglobulin variable-region genes. These findings suggest that exposure-associated gut microbiota contribute to persistent changes in intestinal immune-related gene expression following developmental BDE-99 exposure. Despite these shared transcriptional signatures, direct BDE-99 exposure and BDE-99-associated FMT also produced distinct molecular responses. Direct exposure preferentially altered genes involved in xenobiotic biotransformation, lipid and energy metabolism, biological oxidation, Phase II conjugation, and drug transport, whereas FMT uniquely affected transcriptional pathways associated with antimicrobial peptides, mucosal defense, and nutrient-related processes. These differences indicate that microbiota transplantation reproduces only a subset of the intestinal transcriptional alterations associated with direct chemical exposure.

**Figure 10.**
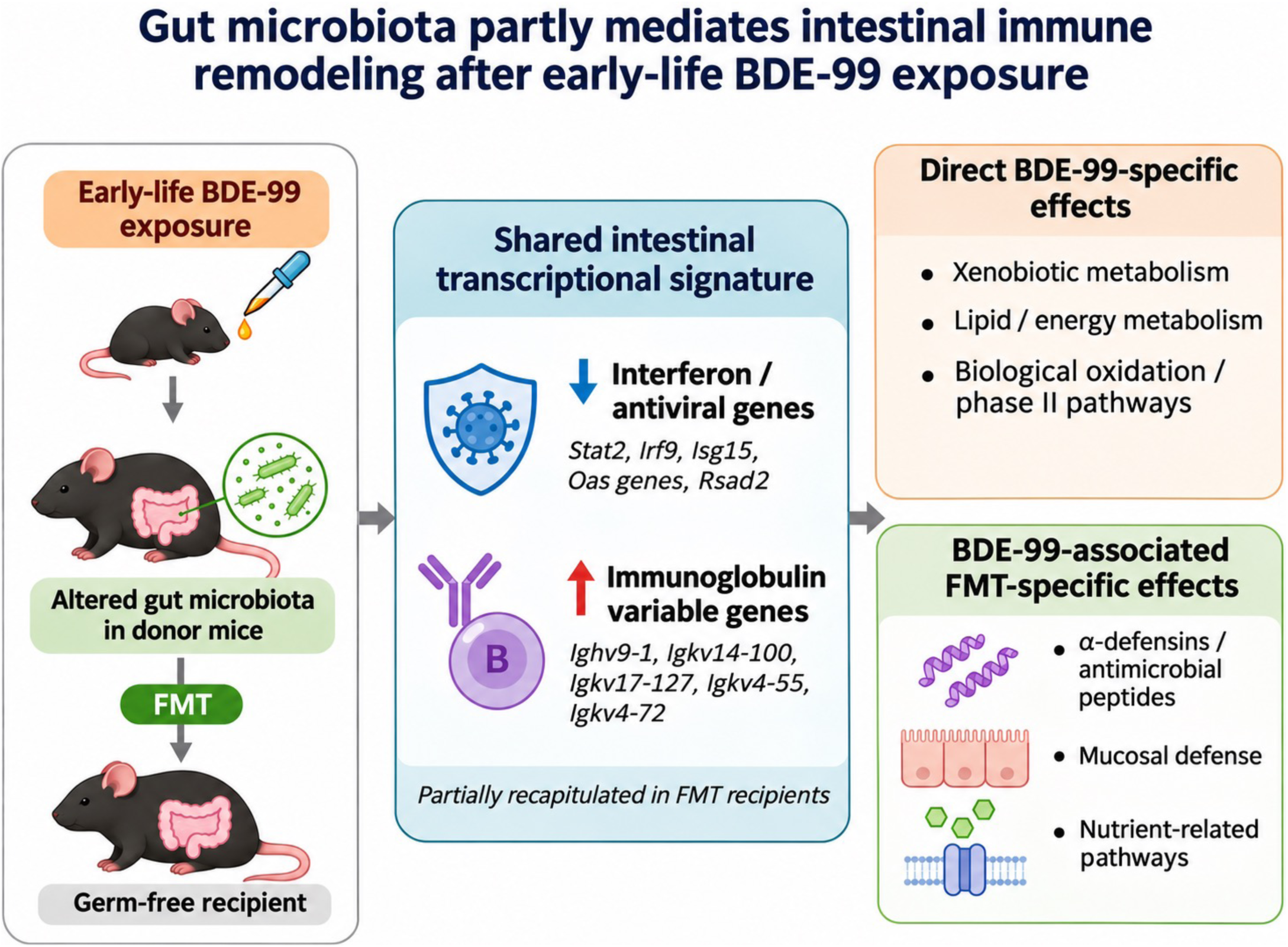
Graphical summary of the direct and gut microbiota-associated intestinal transcriptional effects of early-life BDE-99 exposure. Early-life BDE-99 exposure is associated with persistent alterations in intestinal gene expression and gut microbial communities. Fecal microbiota transplantation from BDE-99-exposed donors into germ-free recipients partially recapitulates the intestinal transcriptional signatures observed following direct exposure, characterized by concordant downregulation of interferon-associated antiviral genes (*Stat2, Irf9, Isg15, Oas* family members, and *Rsad2*) and upregulation of immunoglobulin variable-region genes. Direct BDE-99 exposure preferentially affects transcriptional pathways associated with xenobiotic metabolism, lipid and energy metabolism, biological oxidation, and Phase II conjugation, whereas BDE-99-associated FMT uniquely affects pathways associated with antimicrobial peptides, mucosal defense, and nutrient-related processes. Together, these findings suggest that exposure-associated gut microbiota contribute to long-lasting intestinal transcriptional alterations following early-life BDE-99 exposure. Generative AI disclosure: Generative artificial intelligence (AI) was used solely to assist in the creation and visual refinement of the graphical illustrations. AI was not used to generate, modify, or analyze experimental data. All AI-assisted illustrations were reviewed and checked for scientific accuracy by the authors.

Overall, our study highlighted the gut microbiota as a potential mediator of persistent intestinal molecular responses to early-life environmental toxicant exposure, particularly interferon-associated and immunoglobulin-related transcriptional signatures. These findings provide a foundation for future mechanistic studies investigating how exposure-associated microbial communities and their metabolites influence intestinal gene regulation and whether these transcriptional alterations translate into functional changes in intestinal immunity, xenobiotic metabolism, and epithelial homeostasis.

Our findings of the present study extended our previously work demonstrating that neonatal BDE-99 exposure persistently reprogrammed the gut-liver axis in male mice at 15 months of age (Lim et al. 2024). Using hepatic single-cell RNA sequencing (scRNA-seq), we previously demonstrated that early-life BDE-99 exposure predominantly downregulated xenobiotic- and lipid-metabolizing genes in hepatocytes while increasing proinflammatory transcriptional signatures, hepatic neutrophil abundance, and predicted macrophage migration inhibitory factor (MIF) signaling (Lim et al. 2024). Importantly, these hepatic alterations were accompanied by decreased intestinal tight-junction transcripts (*Tjp1* and *Tjp2*), persistent changes in gut microbial composition, and altered fatty acid metabolites, suggesting that intestinal dysregulation may contribute to long-term hepatic responses. Our present study expanded these observations by providing a comprehensive characterization of intestinal transcriptional responses using bulk RNA-seq. Interestingly, the direction of metabolic and xenobiotic-processing transcriptional alterations differed between the intestine and liver. Whereas our previous study demonstrated that direct early-life BDE-99 exposure predominantly downregulated Phase I and Phase II drug-metabolizing enzymes and transporters in hepatocytes, the present study revealed that the same developmental BDE-99 exposure increased intestinal expression of numerous genes involved in xenobiotic biotransformation, lipid metabolism, biological oxidation, and conjugation. In contrast, transplantation of BDE-99-associated gut microbiota reproduced relatively few of these intestinal drug-processing transcriptional changes. These findings suggest tissue-specific responses to direct BDE-99 exposure, with distinct regulatory patterns in the intestine and liver, and indicate that the persistent intestinal xenobiotic-processing signature is not fully recapitulated by microbiota transplantation.

Another important distinction involves immune-related transcriptional responses. Our previous hepatic scRNA-seq study revealed persistently increased inflammatory signatures involving leukocyte recruitment, cytokine expression, and macrophage-associated signaling, supported by increased hepatic neutrophil abundance and histopathological evidence of mild inflammation, following neonatal BDE-99 exposure (Lim et al. 2024). In contrast, the present intestinal RNA-seq study identified coordinated downregulation of interferon-associated antiviral genes alongside increased immunoglobulin variable-region gene expression. These apparently contrasting patterns suggest that early-life BDE-99 exposure does not induce a uniform immune-related transcriptional response throughout the gut-liver axis. intestinal interferon-associated and immunoglobulin-related pathways may be differentially regulated from hepatic inflammatory signaling programs. This distinction is biologically important because decreased interferon-associated transcription does not necessarily indicate generalized suppression of intestinal immunity, particularly when other immune-related pathways exhibit increased expression.

Importantly, the microbiota transplantation experiments provide complementary evidence connecting the two studies. In our previous investigation (Lim et al. 2024), transplantation of intestinal microbiota from BDE-99-exposed donors into GF recipients decreased intestinal tight-junction transcripts and increased the expression of proinflammatory cytokines, including *Il17*and *Tnf*α, as determined by targeted RT-qPCR. The present study substantially extended these findings by demonstrating that BDE-99-associated microbiota transplantation also partially recapitulates the broader intestinal transcriptional signature observed following direct exposure, particularly the coordinated downregulation of interferon-associated genes and upregulation of immunoglobulin variable-region genes. Furthermore, uniquely downregulated antimicrobial peptide and α-defensin pathways following FMT suggest additional microbiota-associated alterations in intestinal mucosal defense-related transcription. Together, these observations indicate that exposure-associated microbial communities may contribute to multiple, selectively regulated intestinal pathways involving epithelial barrier maintenance, inflammatory cytokine expression, antiviral gene regulation, and antimicrobial defense.

Collectively, our current and previous study (Lim et al. 2024) provide complementary evidence that transient neonatal BDE-99 exposure is associated with persistent, organ-specific molecular alterations within the gut–liver axis, with gut microbiota potentially contributing to a subset of these long-term responses. While our earlier study highlighted hepatic proinflammatory signatures and decreased intestinal tight-junction expression, the present study identifies a broader microbiota-associated intestinal transcriptional signature characterized by altered interferon, immunoglobulin, antimicrobial defense, and xenobiotic-processing pathways. Future integrated single-cell and spatial transcriptomic analyses of intestinal and hepatic tissues, coupled with microbial metabolomics, epithelial barrier assessments, and functional immune studies, will be important for determining how these distinct molecular responses interact across the gut-liver axis.

An intriguing finding is that transplantation of BDE-99-associated gut microbiota into unexposed germ-free mice partially recapitulated the intestinal transcriptional signatures observed following direct BDE-99 exposure. In particular, both experimental conditions exhibited concordant downregulation of interferon-associated antiviral genes and upregulation of immunoglobulin variable-region genes. Previous studies have demonstrated that PBDEs can modulate innate and adaptive immune-related pathways, although the direction and magnitude of these effects vary depending on the congener, exposure regimen, tissue, and experimental model. Notably, low-dose PBDE exposure in mice was previously associated with decreased transcriptional signatures of interferon-stimulated gene factor 3 (ISGF3), a key regulator of type I interferon responses in mammary tissue (Lamkin et al. 2022). Similarly, transcriptomic profiling of human HepaRG cells demonstrated that BDE-99 and BDE-47 altered interferon- and JAK-STAT-associated gene expression (Zhang et al. 2020). In addition, experimental exposure to BDE-99 or PBDE mixtures has been shown to alter IFN-γ production and other cytokines involved in host defense (Lundgren et al. 2009). These findings provide a biological context for the concordant downregulation of intestinal interferon-associated transcripts observed following both direct BDE-99 exposure and BDE-99-associated fecal microbiota transplantation in the present study. PBDE exposure has also been associated with alterations in humoral immune responses, although previous findings are heterogeneous. Exposure to the commercial PBDE mixture DE-71 increased antigen-specific antibody production and B-cell-associated histological features in mink (Martin et al. 2007), whereas another study demonstrated increased B-cell proliferation without significant changes in antigen-specific IgM production in mice (Fair et al. 2012). Conversely, BDE-47 exposure reduced antigen-specific antibody responses in immunized mice (Barletta et al. 2024). These findings suggest that PBDEs can influence B-cell-associated processes, but do not have a uniform direction of effect on humoral immunity. In this context, the concordant upregulation of intestinal immunoglobulin variable-region genes in our study represents a potentially distinct, microbiota-associated transcriptional response. Whether these changes reflect altered intestinal B-cell abundance, immunoglobulin repertoire composition, or antibody production remains to be determined. Importantly, our study extends previous PBDE immunotoxicology research by demonstrating that gut microbiota collected long after neonatal BDE-99 exposure can partially recapitulate interferon-associated and immunoglobulin-related intestinal transcriptional signatures in previously unexposed recipients. This observation suggests that persistent exposure-associated microbial alterations may contribute to the long-term regulation of host immune-related gene expression, even in the absence of direct BDE-99 administration to recipients.

Our findings also revealed a notable distinction between direct BDE-99 exposure and microbiota transplantation in their associations with intestinal xenobiotic-processing genes. Our previous studies demonstrated that the absence of the gut microbiome modifies hepatic drug-processing gene expression and the formation of hydroxylated metabolites of BDE-47 and BDE-99, establishing a functional role for microbial status in host PBDE biotransformation (Li et al. 2017). Our subsequent work demonstrated that short-term exposure to BDE-47 and BDE-99 decreased gut microbial α-diversity, altered numerous bacterial species, and affected microbial bile acid metabolism and host intestinal bile acid transport (Li et al. 2018). Extending these findings to developmental exposure, we observed persistent gut microbial alterations following neonatal BDE-99 exposure, including increased abundance of *Akkermansia muciniphila* in young adulthood (PND 60), accompanied by increased hepatic acetate and succinate (Lim et al. 2021). Interestingly, our subsequent study at 15 months of age revealed persistent alterations in gut microbial composition, including decreased *A. muciniphila, Blautia obeum,* and *Duncaniella muris*, alongside increased *Anaerostipes hadrus, Anaerotignum lactatifermentans,* and *Faecalimonas nexilis* (Lim et al. 2024). The contrasting direction of *A. muciniphila* abundance between young and late adulthood suggests that developmental BDE-99 exposure may produce dynamic, age-dependent microbial responses rather than a fixed dysbiotic signature. Furthermore, we demonstrated that transplantation of BDE-99-associated intestinal microbiota decreased tight-junction gene expression and increased selected inflammatory cytokine transcripts in germ-free recipients (Lim et al. 2024). The present study extends these observations by identifying broader intestinal transcriptional signatures associated with the transplanted microbial communities, particularly interferon-associated and immunoglobulin-related genes. Exploratory microbiome-transcriptome correlations further suggest that bacterial species altered by developmental BDE-99 exposure may be associated with distinct host transcriptional programs. Together, these studies highlight the persistent but dynamic nature of PBDE-associated gut microbial alterations and suggest that their consequences for host gene regulation are both tissue- and pathway-specific.

Several limitations of the present study should be noted. First, the study focused exclusively on male mice, based on our previous findings of greater susceptibility to BDE-99-induced developmental reprogramming within the gut-liver axis (Lim et al. 2021). Therefore, whether similar intestinal transcriptional alterations occur in females remains to be determined. Second, although FMT partially recapitulated the intestinal transcriptional signatures associated with direct BDE-99 exposure, the relatively small sample size, particularly in the vehicle-FMT group, may limit statistical power. Differences in age, microbial colonization history, and experimental conditions between conventional donor mice and ex-germ-free FMT recipients may contribute to differences in intestinal transcriptional profiles. Furthermore, potential contributions from residual chemical or microbial metabolites transferred with the inoculum cannot be excluded. However, this possibility is considered unlikely given the prolonged interval between neonatal exposure (PND2-PND4) and intestinal content collection at 15 months of age; previous toxicokinetic studies demonstrated substantial elimination of BDE-99 within five days following administration to mice (Staskal et al. 2006), whereas approximately half of the absorbed dose was excreted within ten days in rats (Chen et al. 2006). Thus the majority of BDE-99 and its metabolites are expected to be eliminated at 15 months, and the transcriptional alterations observed in FMT recipients are more plausibly associated with persistent changes in the transplanted microbial community than with direct transfer of residual BDE-99. Nevertheless, future studies quantifying BDE-99 and its metabolites in donor intestinal contents would help exclude potential chemical carryover. Another limitation of the study is that intestinal RNA-seq was performed on bulk tissue, preventing identification of the specific epithelial or immune cell populations responsible for the observed transcriptional changes. Importantly, alterations in interferon-associated, immunoglobulin-related, antimicrobial defense, and xenobiotic-processing transcripts do not necessarily translate into corresponding functional changes in immunity, epithelial barrier integrity, or drug metabolism. Finally, although microbiome-transcriptome correlations suggest associations between bacterial taxa and host gene expression, these analyses cannot establish causality or identify the responsible microbial functions. Future studies incorporating both sexes, intestinal single-cell and spatial transcriptomics, defined microbial consortia, microbial metabolomics, and functional assessments of intestinal immunity, barrier integrity, and xenobiotic metabolism will be important for elucidating the mechanisms underlying persistent microbiota-associated intestinal responses to early-life BDE-99 exposure.

Despite these limitations, our study has made several important contributions to understanding the long-term consequences of developmental exposure to environmental contaminants. First, it demonstrated that neonatal BDE-99 exposure is associated with persistent, pathway-specific intestinal transcriptional alterations extending into late adulthood, particularly involving xenobiotic metabolism and immune-related gene expression. Second, by integrating direct exposure and FMT, we provided direct mechanistic evidence that exposure-associated gut microbiota can partially reproduce these long-lasting intestinal transcriptional signatures in previously unexposed hosts. The coordinated downregulation of interferon-associated genes and upregulation of immunoglobulin variable-region genes identify previously underexplored microbiota-associated molecular responses to developmental toxicant exposure. Third, the distinct xenobiotic-processing and antimicrobial defense signatures observed following direct exposure and FMT, respectively, highlight the selective contribution of gut microbiota to different intestinal transcriptional pathways. Together with our previously published hepatic single-cell transcriptomic findings (Lim et al. 2024), these results reveal organ-specific molecular responses to early-life BDE-99 exposure, extending our understanding of persistent developmental reprogramming within the gut-liver axis, and laid the foundation for investigating microbiota-associated molecular markers of long-term exposure effects and developing mechanistic approaches to assess the lasting consequences of environmental toxicants encountered during sensitive developmental windows.

## ACKNOWLEDGEMENTS

The authors would like to thank members of the Cui Laboratory for proof-reading the manuscript.

## FOOTNOTE

This work was supported by the National Institute of Environmental Health Sciences (NIEHS), National Institutes of Health (NIH), through grants R01ES031098, R01ES030197, P30ES030287, and T32ES015459 (Lim), National Institute of Diabetes and Digestive and Kidney Diseases (NIDDK) F31DK139707 (Lim), Environmental Health and Microbiome Research Center (EHMBRACE) at University of Washington, as well as startup funding (Cui) from the Department of Environmental and Molecular Toxicology, College of Agricultural Sciences, Oregon State University.

## Notes

### Competing Interest Statement

The authors have declared no competing interest.

